# Sex Differences in Sugar Seeking Depend on Satiety and Circadian Phase

**DOI:** 10.64898/2026.12.22.775245

**Authors:** JM Zemp, LN Callan, AJV Caroland-Williams, UP Patel, FL VanVorst, AD Patel, FM Hoang, SB Patel, CE Arant, CA Belflower, JC Gaines, RC Rudd, A Datta, DK Patel, Ali Gheidi

**Author notes:** Corresponding author Mercer University School of Medicine Dept. Of Biomedical Sciences 1501 Mercer University Drive Macon, GA 31207.

## Abstract

**Background:** Sex differences in reward-seeking behavior are reported in some studies but are inconsistent or absent in others, suggesting that they may appear under certain physiological or environmental conditions. Circadian phase and caloric manipulation are two variables that affect reward approach and consumption independently, yet their interaction between the sexes is unclear.

**Methods:** Food-restricted and non-food-restricted adult male and female Sprague Dawley rats were trained on an operant sugar pellet self-administration task under a fixed-ratio 1 (FR1) schedule during their active (dark cycle) and inactive (light cycle) circadian phases. Vaginal lavages were collected daily in females, and the cytology was examined to estimate estrous-phase-associated estradiol levels.

**Results:** Sex differences in sugar self-administration emerged exclusively when animals were food restricted, regardless of the light/dark cycle. During the dark cycle, food-restricted males pressed the active lever more than females specifically when the reward was not available due to a 45s timeout period that was indicated by a cue light. During the light cycle, however, food-restricted males pressed the active lever more than females across all measures. Furthermore, estrous-associated estradiol levels did not correlate with lever pressing in female rats.

**Conclusions:** These results suggest that environmental and metabolic manipulation can have different effects on reward seeking between the sexes and may explain some discrepancies in the preclinical reward-seeking literature.

**Highlights:**

- Sex differences in operant sugar seeking emerged only under food restriction, with males responding more than females during both light and dark phases.
- During the dark phase, greater responding in food-restricted males was driven by presses during the timeout period, when sugar was unavailable.
- During the light phase, food-restricted males exhibited greater rewarded and unrewarded active-lever responding than females.
- No significant sex differences were detected under unrestricted feeding during either circadian phase.
- These findings identify feeding status and testing phase as important experimental conditions shaping the expression of sex differences in reward seeking.

**Plain English Summary:** In scientific research, male and female animals show different behaviors when it comes to seeking food or drugs, but these differences are not always consistent across studies. Methodological variations across studies have been used to explain these conflicting findings. We hypothesized that environmental factors and the animal’s internal physiological state interact to influence sex differences. This study aimed to understand whether feeding status and time of day influence when and how sex differences in reward seeking emerge. We trained both male and female rats to press a lever that delivers a sugar reward during either their active night-time phase or their inactive day-time phase while testing them under a fully fed state and under food-restricted conditions. We measured total lever presses and noted the timing of their responses relative to reward availability. We found no differences in seeking behavior between males and females when rats were fully fed, regardless of the time of day. However, under food restriction, males pressed more than females for sugar reward, in both active and inactive phases. The time of day influenced a pattern of lever pressing in food-restricted males. We found that, during the active night-time phase, food-restricted males pressed for sugar more than females even when the reward was not available to them, whereas during their inactive day-time phase, food-restricted males timed their presses to receive more reward than the females. These results show that physiological (metabolic) state interacts with environmental factors (circadian phase) to modulate sex differences in reward seeking.

## Background

Several preclinical investigators have documented the existence of sex differences in reward seeking behavior [1-16]. These investigations have revealed that, in most cases, female rats are more vulnerable to drugs of abuse [9-11] and palatable food [1-4, 8]. Female rats have been reported to show greater sucrose preference and consumption than males and exhibit greater responding during extinction for cues previously associated with sucrose [3]. Similarly, female mice have shown greater operant responding and motivation for sucrose than males [5], and greater motivation for sucrose has also been reported in female rats under progressive-ratio conditions [4]. However, these sex differences are not consistently observed across studies. Some studies have reported no significant sex differences in sucrose intake or preference [6], whereas others have found greater sucrose seeking and consumption in males rather than females [7].

Under varying circadian phases, sex differences have also been reported in the consumption of both palatable foods [12] and drugs of abuse [10, 12-13]. Female mice consume palatable food at higher rates during the light cycle than males but male mice in the dark cycle consume more food than females [12]. However, females consume more alcohol when it is offered later in their inactive phase (light cycle), whereas alcohol intake in males does not vary across the active phase (dark cycle) [13]. Although cocaine self-administration initially does not differ between males and females under a 24-hour-access discrete-trial procedure, females progressively consume more cocaine during their inactive phase by the end of training [10]. These findings, highlight time of day testing, as a factor in sex differences.

Feeding status has also been shown to influence sex differences in the seeking and consumption of sugar and other palatable food rewards [1, 11, 14-16, 18]. However, studies investigating the relationship between sex and food restriction in palatable food have not found striking differences, [1, 8, 16] and inconsistent findings have been shown in drugs of abuse [11, 14-15]. Food-restricted female rats have been documented to both show increased levels of preference for cocaine [14] and no difference relative to males [15]. When comparing ad libitum (adlib) feeding vs. restricted feeding, females take more cocaine than males only when food restricted [11].

Although discrepancies among these studies may be explained by differences in procedures, apparatuses, animal strains or species, and reinforcer type, an alternative possibility is that sex, metabolic state, and circadian phase interact to influence reward seeking and taking. Relatively little is known about how these variables (circadian phase and feeding status) interact during the acquisition of palatable food self-administration. This is important because food restriction is commonly used to facilitate operant responding for food rewards, yet its effects may differ depending on whether testing occurs during the light or dark cycle and the animal’s sex. In the present study, we examined whether sex differences in sugar acquisition are influenced by the interaction between circadian phase and food-restriction state. We found that sex differences emerged under food-restricted conditions regardless of the time of testing, while circadian phase influenced how strongly sugar-seeking behaviors were expressed. These findings suggest that sex differences in reward acquisition are context dependent and become most apparent through the combined effects of metabolic state and circadian phase.

## Methods

Adult male (*n* = 24; baseline weight range: 260 – 530 g) and female (*n* = 28; baseline weight range: 200 – 330 g) Sprague Dawley rats were used in this study. Rats were age-matched using littermates within each acquisition cohort and a target age range of 3 – 6 months at the start of acquisition to control for age-related variability and developmental stage. Weight parameters are established to control for metabolic need. Weight ranges represent baseline values prior to acquisition sessions and reflect expected sexual dimorphism and differences in experimental conditions. Rats were studied and housed under either a 12:12 h light/dark cycle (lights on at 06:00 h) or a reversed 12:12 h hour light/dark cycle (lights off at 06:00 h), depending on the group’s experimental condition assignment (See Diagram 1). Food-restricted rats received 5% of their starting body weight in food (LabDiet 5001™) daily. This laboratory-established feeding protocol was used to induce sustained weight loss in rats within the study’s age and weight ranges. Body weights were monitored daily to ensure that subjects were consistently food-restricted and that weight loss did not exceed 15% of starting body weight. Food restriction protocols were started a day prior to sugar acquisition sessions and were continued throughout sugar acquisition. To minimize potential olfactory cues between sexes, all rats were housed individually either in closed-top cages equipped with air-filter systems (Tecniplast™) or were housed in standard wire-top cages in separate housing locations. Protective equipment and handling equipment were sprayed with 70% ethanol before handling opposite sexes and any experimental equipment used during the study was cleaned daily using Peroxigard™ and 70% ethanol.

All rats underwent daily 1 h sugar acquisition sessions under a FR1 reinforcement schedule (09:00 – 10:00 h) in Med Associates operant conditioning chambers. All chambers were equipped with a house light and a food trough connected to a sugar pellet dispenser. Each chamber contained an active, rewarding lever paired with a cue light and an inactive lever. The inactive lever yielded no programmed consequence upon interaction to serve as a control for non-specific responding, while the paired cue light indicated a 45 s timeout period after a reward (45 mg banana-flavored sugar pellet) was dispensed. During the timeout period, the active lever did not dispense a reward. This acted as a measure for non-reinforced responding. Sugar acquisition sessions were conducted once per day for the number of days assigned to each experimental condition. Acquisition durations were selected based on established protocols empirically optimized in our laboratory to ensure rodents exhibited operant learning and active/inactive lever discrimination (See Diagram 1). Group 1 (male *n* = 9; female *n* = 12) completed 10 days of sugar acquisition in the dark-cycle under food restriction, Group 2 (male *n* = 7; female *n* = 8) completed 10 days of sugar acquisition in the light cycle under food restriction, and Group 3 (male *n* = 8; female *n* = 8) completed 10 days of sugar acquisition in the dark cycle followed by a 10 day adjustment period to the light-cycle testing condition (lights on at 06:00 h – 18:00 h), and concluded with 5 days of operant testing in the light cycle (all sugar acquisition periods under adlib-feeding conditions. This cross-over event in group 3 was implemented to assess potential sex differences in active-lever pressing under different circadian testing conditions during adlib-feeding. Since acquisition of the operant task had already been established during the initial 10 days of dark-cycle testing, 5 additional days of light-cycle operant testing were selected to examine potential sex differences in established operant responding following a transition in circadian conditions.

Vaginal lavages were collected daily throughout acquisition before each session using sterile saline, placed from glass dropper directly onto a microscope slide. This timing was selected to maintain temporal accuracy, as estrous phase may shift during the hours surrounding operant testing. This method allowed for a reliable assessment of the relationship between estrous phase and operant responding. To minimize differences in handling stress across sexes, males received sham lavages daily before each session using sterile saline from a glass dropper applied to the anogenital area. Lavage samples were examined immediately without staining or fixation under a brightfield microscope at 250x (25x eyepiece, 10x objective lens) magnification to determine the estrous phase. Estrous phase was identified based on the relative proportions of vaginal cell types observed under microscopy. Proestrus is characterized by a predominance of nucleated epithelial cells. Estrus is primarily composed of recently lysed or anucleate keratinized epithelial cells. Metestrus is composed of an equal abundance in epithelial cells, keratinized epithelial cells, and leukocytes, while diestrus is characterized by the predominance of leukocytes [17]. For analytical purposes, these phases were grouped into proestrus/estrus and metestrus/diestrus groups based on temporal patterns of hormonal fluctuation throughout the estrous cycle. Proestrus and estrus phases encompass the periovulatory period associated with a rise and subsequent decline in estradiol, whereas metestrus and diestrus represent subsequent stages of the periovulatory cycle and is generally characterized by lower circulating estradiol concentrations [18, 19]. Knowing this, subjects were classified as either proestrus/estrus or metestrus/diestrus based on the most frequently occurring estrous phase during the last five days of acquisition, and average rewarded-active-lever presses over those final five days were compared between groups. This method of grouping phases allowed examination of differences in operant responding across broad estrous-cycle periods rather than individual stages.

## Statistical Analysis

All data were graphed and analyzed using GraphPad Prism 10 or SPSS (v31) with statistical significance set at *p* ≤ 0.05. From an initial sample of 71 subjects (35 males; 36 females), a total of 19 subjects were excluded based on pre-established inclusion/exclusion criteria prior to rigorous statistical analysis. Of those 19 subjects, 8 females were removed from the light-cycle-food-restricted condition (initial *n* = 16) for not completing 10 consecutive days of sugar acquisition. 11 males were removed from the dark-cycle-food-restricted condition (initial *n* = 20) for falling outside of weight parameters (250 - 350 g) prior to food restriction. These weight-based exclusion criteria were established prior to acquisition and applied independently of operant behavior. To assess whether these exclusions influenced the observed sex differences, analyses were repeated with the excluded males included and revealed significant sex differences remained (Supplemental Figs. 1-3). Baseline weight parameters are in place to ensure cohorts maintained standardized physical profiles. All data meeting the pre-established criteria were included in the statistical outlier analysis using the ROUT method (*Q* = 1%). One female was identified as an outlier in the lavage data set and was removed from the group categorized as ‘high estradiol’ (initial *n* = 6) due to excessively high active-lever presses. The remaining 52 subjects (male *n* = 24; female *n* = 28) were analyzed using the following methods.

Acquisition of operant responding and lever discrimination during training sessions were assessed using several lever-pressing measures: unrewarded-active-lever pressing, rewarded-active-lever pressing, total active-lever pressing (unrewarded and rewarded) and inactive-lever pressing. Unrewarded-active-lever pressing was calculated for each subject per day by subtracting reward dispensed from total active-lever pressing. For each experimental condition, these measures were analyzed using either mixed-effects models or two/three-way repeated-measures ANOVAs. To assess general lever discrimination, Sex (male vs. female) was treated as a between-subjects factor, while Lever Type (active vs. inactive) and Day served as within-subjects repeated measures. When analyzing more specific active-lever metrics (e.g., rewarded and unrewarded-active-lever presses), Sex was evaluated across Days. If sphericity was violated, the Greenhouse-Geisser correction was used. Since lever discrimination had been established during the dark cycle under adlib-feeding conditions, crossover testing of group 3 (where the light-cycle change occurred) evaluated active-lever pressing over the 5 days of sugar acquisition under light-cycle-adlib-feeding conditions per sex and was compared using an unpaired, two-tailed independent sample t-test.

Grouped estrous phases in accordance to periovulation and total active-lever pressing comparisons were analyzed using an unpaired, two-tailed independent sample t-test for each experimental condition except one. Light-cycle-food-restricted females revealed a naturally occurring, uneven distribution across estradiol levels with subjects being categorized exclusively in the metestrus/diestrus group, therefore no statistical analyses were conducted for this condition. It is important to note that, for the lavage dataset, the sample size is low and are therefore, underpowered for statistical analyses and vulnerable to Type 2 error. Nonetheless, these data were included to provide preliminary insight into potential estrous-related differences in operant responding under varied feeding and circadian condition as well as to inform future investigations.

Correlations were done to confirm that body weight did not influence performance on the individual subject level. Pearson correlation analyses were conducted for the last 5 sessions of acquisition between sexes to compare average active-lever pressing to the average body weight (g) per subject for each experimental condition. Similar analyses were conducted to confirm that individual subjects were not predetermined to have higher responding from the start. Pearson correlation analyses were used to compare the average active-lever pressing during the first 2 sessions and the final 5 sessions for each experimental condition except for the light-cycle-adlib-feeding condition. Because the light-cycle-adlib-feeding group only had 5 days of acquisition data, this condition was unable to be split into earlier and later phases of testing for a correlation analysis.

The number of sugar pellets remaining in the food trough was recorded after each acquisition session to assess reward consumption. Rats generally consumed all pellets delivered upon a rewarded active-lever press, but leftover sugar pellets were subtracted from active-lever responding. Therefore, the number of pellets earned was used as an approximation of sugar intake. Sugar intake normalized to body weight (mg/kg) was plotted over the 10-day acquisition period for each condition. Normalized intake (mg/kg) was calculated for each subject by multiplying the number of sugar pellets earned by the weight of each sugar pellet (45mg), then dividing that product by body weight in kilograms. Sex differences were analyzed using a two-way ANOVA. This allowed examination of sex differences in sugar consumption relative to body weight under varied feeding and lighting conditions.

## Results

Both males and females pressed the active lever more than the inactive lever throughout acquisition in all groups: dark-cycle-food-restricted (*F* (1,19) = 51.37, \*\*\**p* < 0.001; Fig. 1a), light-cycle-food-restricted (*F* (1, 13) = 228.3, \*\*\**p* < 0.001; Fig. 2a), and non-food-restricted conditions (*F* (1,14) = 41.25, \*\*\**p* < 0.001; Fig. 3a). Further analysis showed that males pressed the active lever more in total than females under conditions of dark-cycle and food restriction with a significant Sex x Lever Type interaction (*F* (1, 171) = 4.184, \**p* = 0.042; Fig. 1a) while the light-cycle-food-restricted condition revealed a significant main effect of sex (*F* (1, 117) = 22.25, \*\*\**p* < 0.001; Fig. 2a) as well as a significant Sex x Lever Type interaction (*F* (1, 117) = 22.80, \*\*\**p* < 0.001; Fig. 2a). Bonferroni post hoc comparisons revealed no significant sex differences in inactive-lever pressing on any day of acquisition under any experimental condition. This difference was mainly attributed to males pressing more during unrewarded-active-lever trials in the dark-cycle-food-restricted group (*F* (1,19) = 5.049, \**p* = 0.037; Fig. 1b) while males pressed more during both the rewarded (*F* (1,13) = 30.83, \*\*\**p* < 0.001; Fig. 2c) and unrewarded (*F* (1,13) = 11.07, \*\**p* = 0.005; Fig. 2b) trials in the light-cycle-food-restricted group. In the group where food was available and with lights off, sexes did not differ (See Fig. 3a), nor did changing their light cycle affect lever pressing on any measure (See Fig. 3). When examining the active-lever pressing across grouped estrous phases, no differences between proestrus/estrus and metestrus/diestrus groups were revealed regardless of feeding or lighting conditions (See Fig. 4). However, these are preliminary findings given the limited sample size for this measure.

**Figure 1.**
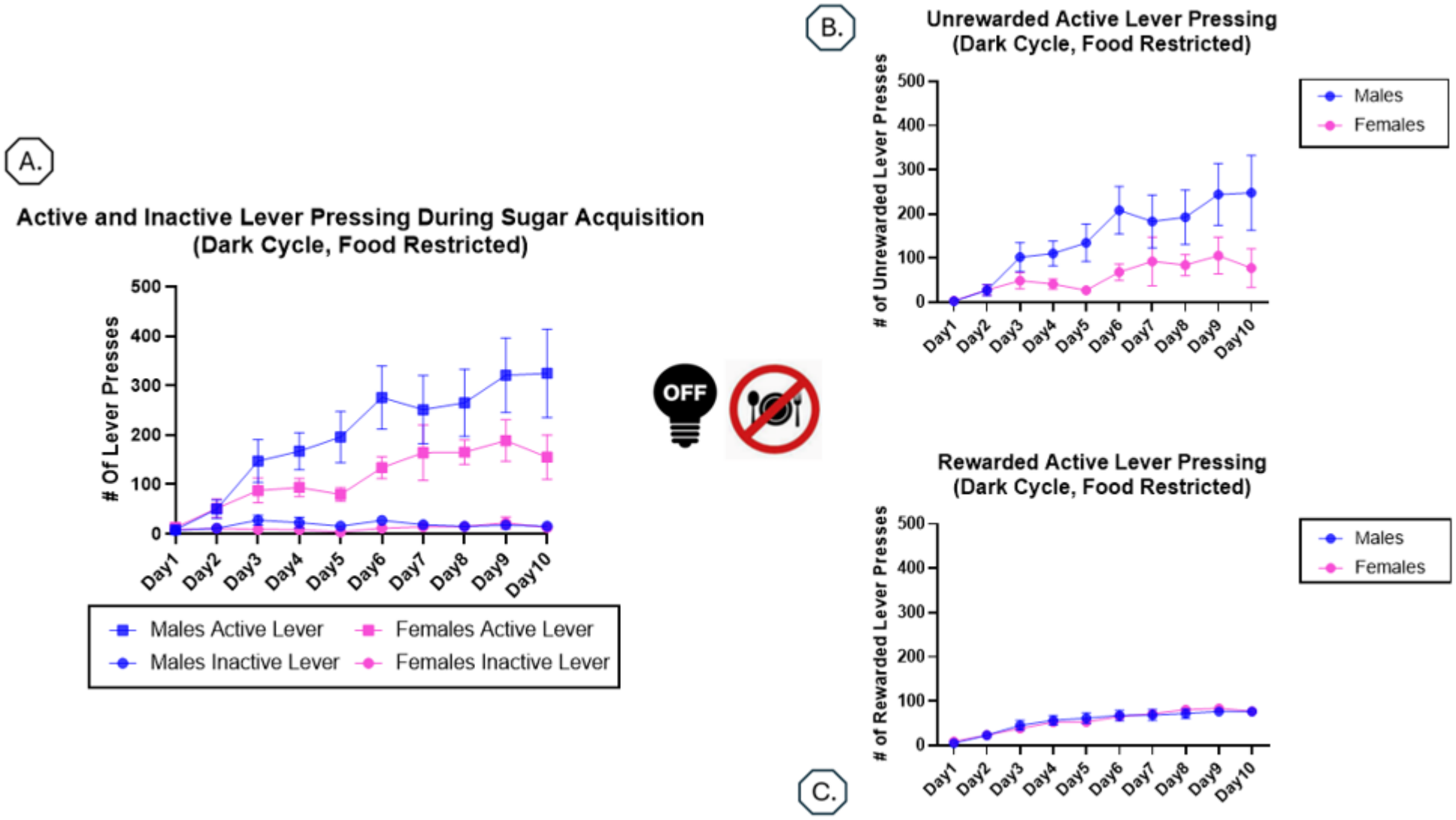
Males Press the Active Lever More in Total Than Females as Well as During Inter-Trial Intervals but Receive the Same Amount of Sugar Reward as Females Under Food Restricted Conditions in the Dark Cycle. <u>***1a***</u>. Significant main effects of Day (*F* (1.8159, 34.49) = 11.84, \*\*\**p* < 0.001) and Lever Type (*F* (1,19) = 51.37, \*\*\**p* < 0.001). Significant two-way interactions of Day x Lever type (*F* (2.511, 47.72) = 13.83, \*\*\**p* < 0.001) and Sex x Lever type (*F* (1, 171) = 4.184, \**p* = 0.042). <u>***1b***</u>. Significant main effects of Day (*F* (1.842, 34.99) = 7.882, \*\**p* = 0.002) and Sex (*F* (1,19) = 5.049, \**p* = 0.037). Significant two-way interaction of Day x Sex (*F* (9,171) = 1.979, \**p* = 0.044). <u>***1c***</u>. Significant main effect of Day (*F* (1.585, 30.12) =40.86, \*\*\**p* < 0.001).

**Figure 2.**
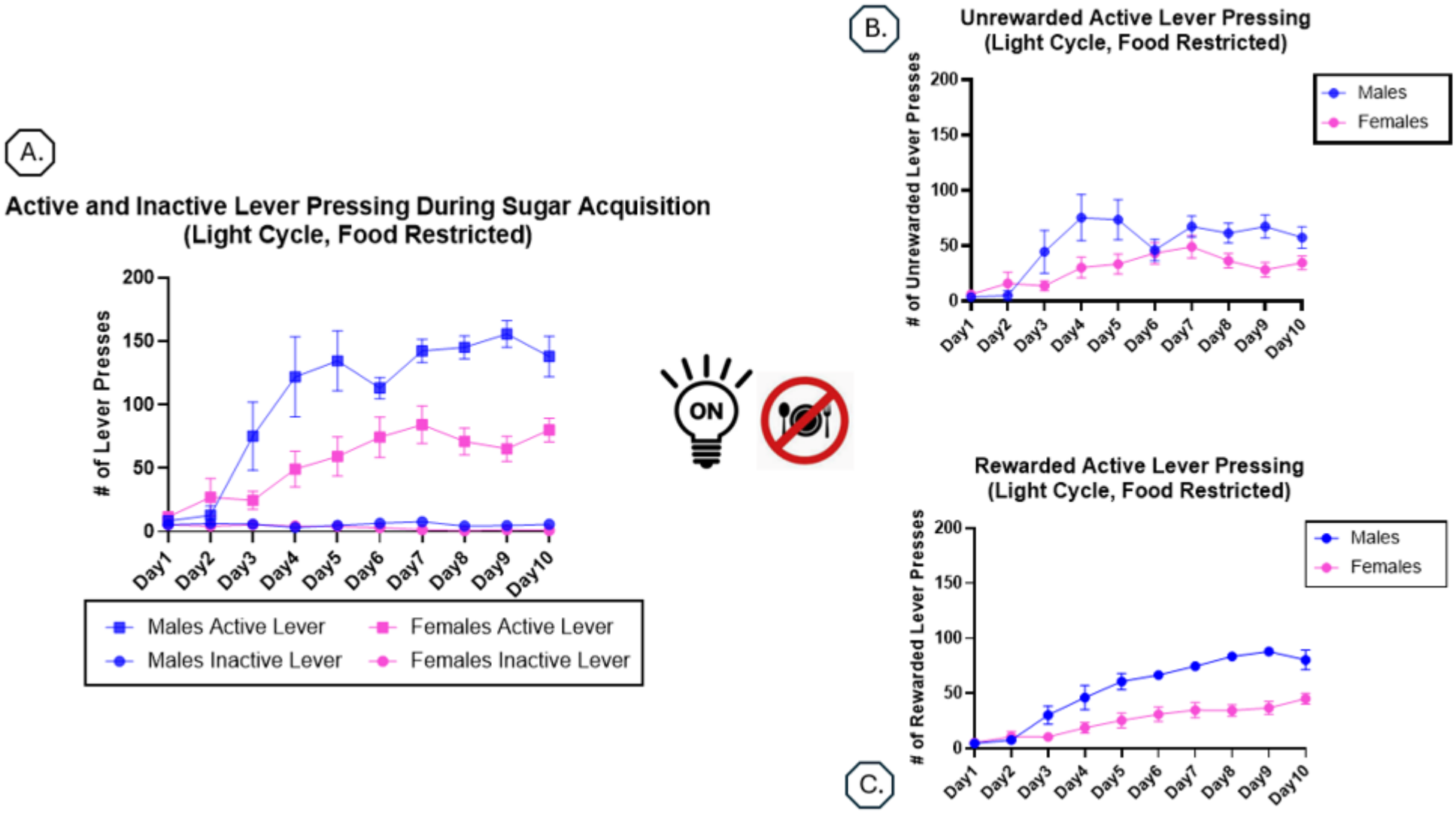
Males Press the Active Lever More and Receive More Sugar Reward Than Females Under Food Restricted Conditions in the Light Cycle. <u>***2a***</u>. Significant main effects of Day (*F* (3.470, 45.11) = 16.20, \*\*\**p* < 0.001), Lever Type (*F* (1, 13) = 228.3, \*\*\**p* < 0.001) and Sex (*F* (1, 117) = 22.25, \*\*\**p* < 0.001). Significant two-way interactions of Day x Sex (*F* (9, 117) = 3.39, \*\*\**p* < 0.001), Day x Lever Type (*F* (1.923, 25.00) = 17.62, \*\*\**p* < 0.001), Sex x Lever Type (*F* (1, 117) = 22.80, \*\*\**p* < 0.001). Significant three-way interaction of Day x Sex x Lever Type (*F* (9, 117) = 3.217, \*\**p* < 0.002). <u>***2b***</u>. Significant main effects of Day (*F* (3.422, 44.49) = 7.141, \*\*\**p* < 0.001) and Sex (*F* (1,13) = 11.07, \*\**p* = 0.005). <u>***2c***</u>. Significant main effects of Day (*F* (2.067, 26.87) = 47.57, \*\*\**p* < 0.001) and Sex (*F* (1,13) = 30.83, \*\*\**p* < 0.001). Significant two-way interaction of Day x Sex (*F* (9, 117) = 8.694, \*\*\**p* < 0.001).

**Figure 3.**
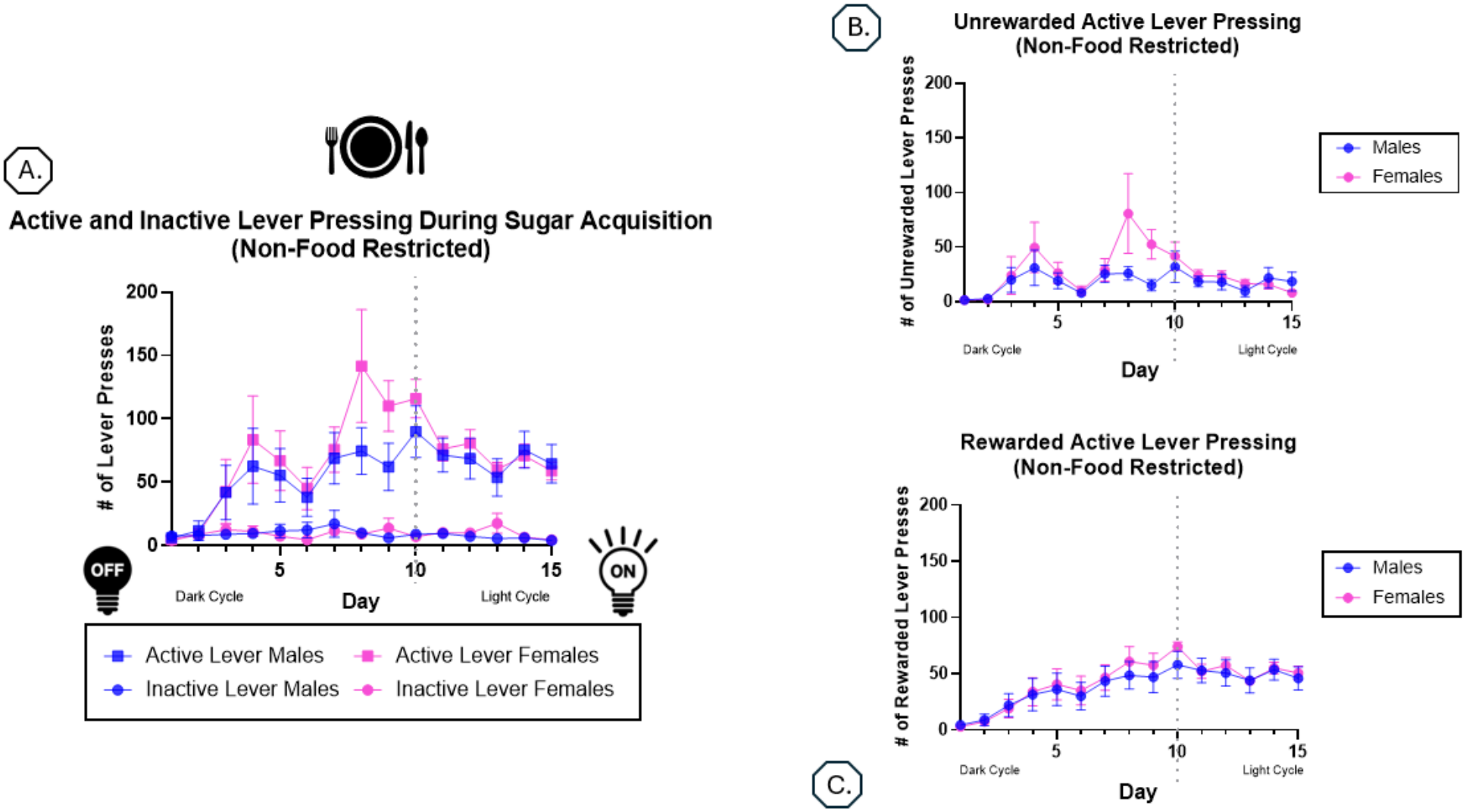
No Sex Differentiation Revealed Under Conditions of Food Ad Libitum Regardless of Circadian Cycle. <u>***3a***</u>. <u>Dark Cycle:</u> Significant main effects of Day (*F* (2.293, 32.10) = 6.989, \*\**p* = 0.002) and Lever Type (F (1,14) = 41.25, ***p < 0.001). Significant interaction of Day x Lever Type (*F* (2.288, 32.03) = 7.767, \*\**p* = 0.001). <u>Light Cycle:</u> No significant differences between sexes.<u>***3b***</u>. <u>Dark Cycle:</u> Significant main effect of Day (*F* (2.986, 41.80) = 3.413, \**p* < 0.05). <u>Light Cycle:</u> No significant differences between sexes. <u>***3c***. Dark Cycle:</u> Significant main effect of Day (*F* (1.553, 21.74) = 16.1, \**p* < 0.05). <u>Light Cycle:</u> No significant differences between sexes.

**Figure 4.**
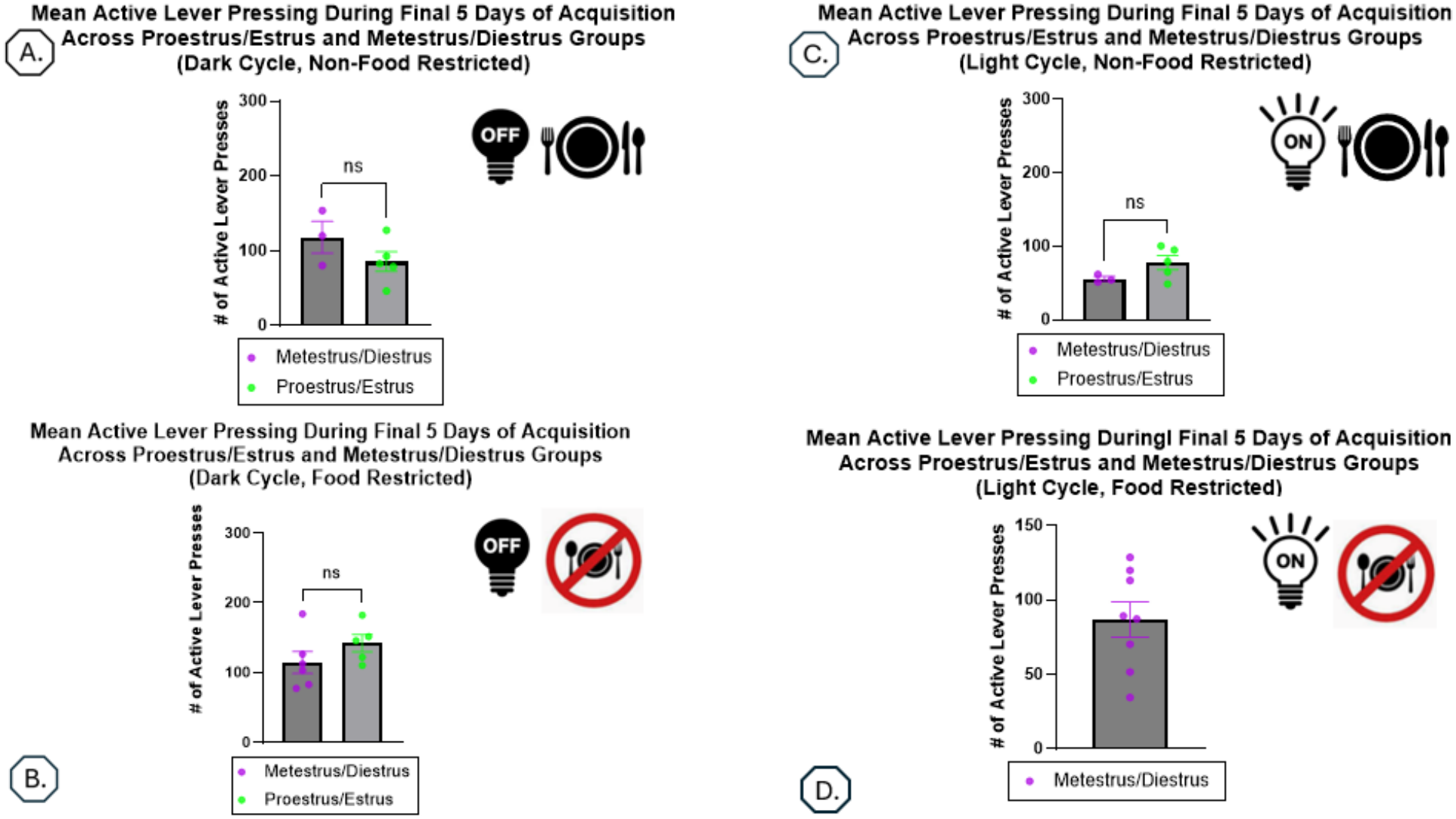
Active Lever Pressing Across Grouped Estrous Phases. <u>***4a***</u>. No significant differences across estradiol groups. <u>***4b***</u>. No significant differences across estradiol groups. <u>***4c***</u>. No significant differences across estradiol groups. <u>***4d***</u>. Unable to conduct statistical analyses due to naturally occurring uneven distribution across estradiol groups.

Pearson correlation analyses were conducted within each sex separately to account for sexually dimorphic weight ranges. Average body weight did not correlate with active-lever pressing in females under any feeding or lighting condition, nor did it correlate with active-lever pressing in males under the light-cycle condition regardless of feeding status (See Table 1). However, a significant negative relationship between average body weight and active-lever pressing was revealed among males in the dark-cycle-food-restricted condition (See Table 1). This correlation occurred despite body weights being statistically identical across light and dark-cycle testing within each sex and feeding status (data not shown). When comparing the number of active-lever presses during the initial training with that at the end, no correlations were found in any groups (See Table 2).

**Table 1.** Pearson Correlation Analyses Between Mean Body Weight and Mean Active Lever Pressing During the Final Five Sessions Across Sexes.

| **Experimental Condition** | **Female**<br>***n*** | **Female**<br>**Pearson *r*** | ***p* value** | **Male**<br>***n*** | **Male**<br>**Pearson *r*** | ***p* value** |
|---|---|---|---|---|---|---|
| **Dark cycle,**<br>**Food Restricted** | 12 | 0.03649 | .910 | 9 | -0.7699 | .**015 \*** |
| **Light Cycle,**<br>**Food Restricted** | 8 | -0.2904 | .485 | 7 | 0.06481 | .890 |
| **Dark cycle,**<br>**Ad libitum** | 8 | 0.6949 | .056 | 8 | -0.1679 | .691 |
| **Light Cycle**<br>**Ad libitum** | 8 | 0.1922 | .648 | 8 | -0.3434 | .405 |

**Table 2.** Pearson Correlation Analyses Between Mean Active Lever Pressing During the First Two and Final Five Sessions.

| **Experimental Condition** | ***n*** | **Pearson *r*** | **95% CI for *r*** | ***p* value** |
|---|---|---|---|---|
| **Dark Cycle,<br>Food Restricted** | 21 | -0.02606 | -0.4527 to 0.4102 | .911 |
| **Light Cycle,<br>Food Restricted** | 15 | -0.03956 | -0.5409 to 0.4825 | .889 |
| **Dark Cycle,<br>Ad Libitum** | 16 | 0.3830 | -0.1391 to 0.7385 | .143 |
| **Light Cycle,<br>Ad Libitum** | N/a | N/a | N/a | N/a |

Analysis of sugar intake normalized to body weight revealed a significant main effect of Sex (*F* (1, 13) = 9.246, \*\**p* = 0.009; Fig. 5a) and a significant interaction of Day x Sex (*F* (9, 117) = 4.477, \*\*\**p* < 0.001; Fig. 5a) for the light-cycle-food-restricted condition. Bonferroni post hoc comparisons revealed greater normalized sugar intake in males than females on acquisition days 8 and 9 of this condition. Significant main effect of Sex was also observed in the light-cycle-adlib-feeding condition (*F* (1, 14) = 9.685, \*\**p* =0.008; Fig. 5c) with females consuming more sugar reward than males. Further significant main effects of Sex were not observed under the remaining conditions. However, a significant interaction of Day x Sex (*F* (9, 126) = 2.214, \**p* = 0.025; Fig. 5c) was observed under dark-cycle-adlib-feeding conditions with Bonferroni post hoc comparisons revealing greater normalized sugar intake in females than males on acquisition days 9 and 10.

**Figure 5.**
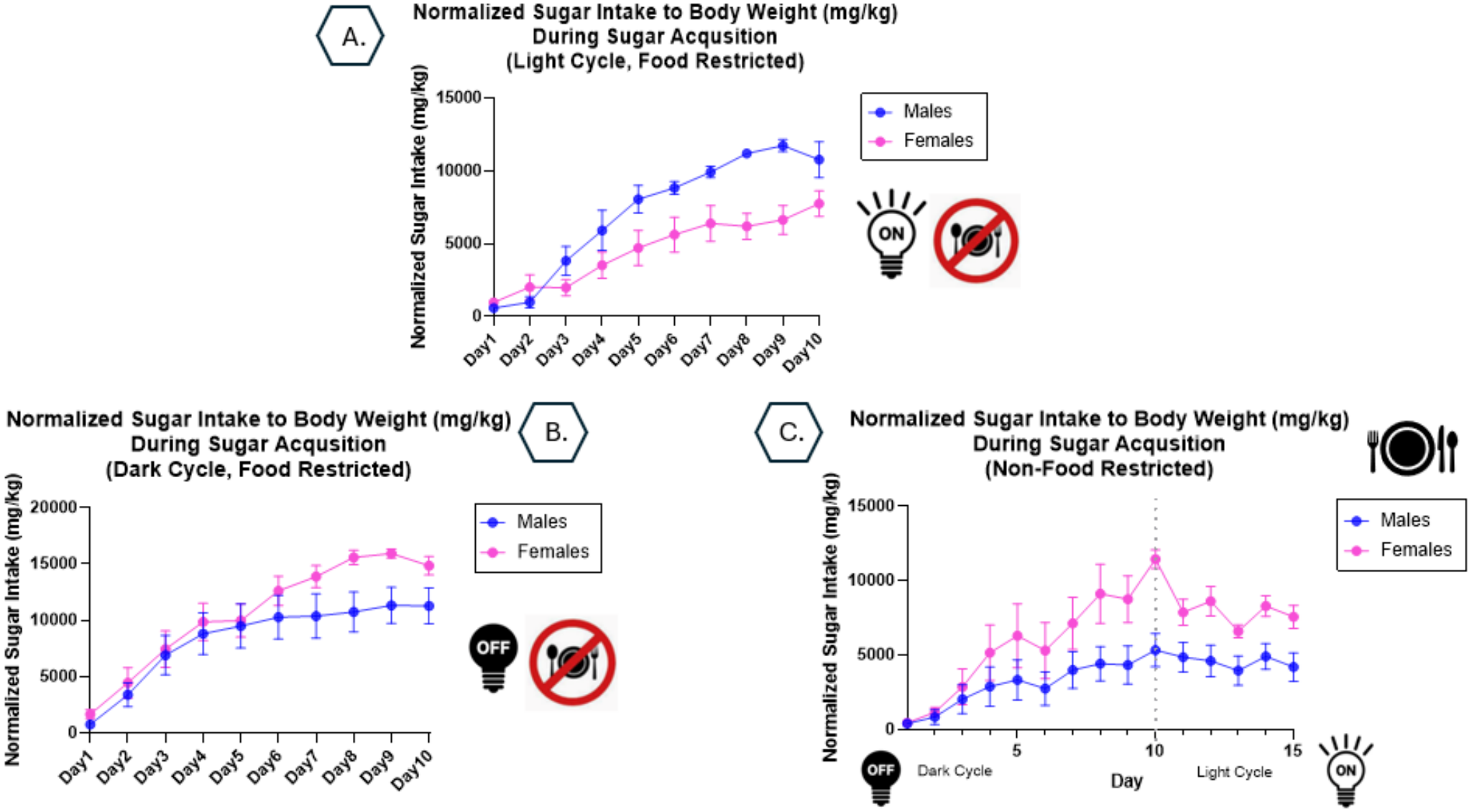
Sex Differences in Body Weight-Normalized Sugar Intake Vary Across Feeding Conditions and Circadian Phases. <u>***5a***</u>. Significant main effects of Sex (*F* (1, 13) = 9.246, \*\**p* = 0.009) and Day (*F* (2.096, 27.25) = 45.23, \*\*\**p* < 0.001). Significant interaction of Day x Sex (*F* (9, 117) = 4.477, \*\*\**p* < 0.001). <u>***5b***</u>. No significant main effect of Sex but a significant main effect of Day (*F* (1.581, 30.03) = 39.83, \*\*\**p* < 0.001). No significant two-way interaction observed. <u>***5c***</u>. <u>Dark Cycle:</u> Significant main effect of Day (*F* (1.662, 23.27) = 14.87, \*\*\**p* < 0.001) and significant interaction of Day x Sex (*F* (9, 126) = 2.214, \**p* = 0.025). <u>Light Cycle:</u> Significant main effect of sex (*F* (1, 14) = 9.685, \*\**p* = 0.008).

## Discussion

Across all conditions, both males and females successfully learned to discriminate between the active, rewarding lever and the inactive, non-rewarding lever and preferentially pressed for sugar pellet reward. This indicated uniform obtainment of the operant task. Additionally, rats overall increased their active-lever pressing across days. Sex differences emerged selectively under food-restricted conditions, whereas no sex differences in operant responding were observed when rats were non-food-restricted, regardless of the circadian phase. Previous findings have revealed estrous-related differences in operant responding for sugar reward, with females exhibiting reduced active-lever responding and sugar consumption during the estrus phase in comparison to rats in metestrus and diestrus phases under progressive-ratio reinforcement schedules [20].

However, the lack of statistically significant differences across grouped estrous phases in females of all conditions cannot be reliably interpreted due to the small sample size of the lavage dataset per condition. This pattern suggests that metabolic state was a necessary condition for revealing sex-dependent variance in sugar-seeking behaviors. Moreover, under food-restricted conditions, sex differences in operant responding varied across light vs. dark-cycle testing, with distinct response patterns that emerged under different circadian phases. Together, these findings indicate that food restriction enables the emergence of sex differences in sugar-seeking behaviors while the circadian phase influences how those differences are expressed.

Under dark-cycle-food-restricted conditions, males pressed the active lever more and had higher presses during unrewarded trials when sugar delivery was not available. But when the lights were on and the rats’ food restricted, males pressed the active lever more in total, during rewarded and non-rewarded trials. These differences could be partially explained by a ceiling effect that occurred under the dark-cycle-food-restricted condition, where both males and females obtained the maximum number of sugar pellets that could be awarded during the 1-hour session given the timeout periods. These differences in responding could also be partially associated with weight, as the males in the dark-cycle-food-restricted group had a negative correlation between body weight and lever pressing. However, these correlations did not reach similar statistical significance in males that were trained under light-cycle-food-restricted conditions. Additionally, inclusion of weight-based excluded subjects did not alter the overall findings regarding sex differences in operant responding or observed correlations between body weight and active-lever pressing, suggesting that weight-based subject exclusion did not primarily influence our original behavioral findings. Further analysis of sugar intake normalized to body weight was conducted to examine whether sex differences in reward acquisition persisted when accounting for sexually dimorphic body weights. Under dark-cycle-food-restricted conditions, no significant sex differences in normalized sugar intake emerged, consistent with the lack of statistical differences in rewarded active-lever responding and the potential ceiling effect. Under light-cycle-food-restricted conditions, males exhibited greater normalized sugar intake than females during later acquisition, consistent with their greater rewarded-active-lever pressing during later acquisition. Although females exhibited greater normalized sugar intake over males under adlib feeding in the dark cycle, no significant sex differences overall were observed when analyzing total lever pressing, rewarded or unrewarded active-lever responding. Following the transition to light-cycle testing of the adlib-feeding condition, sex differences in normalized sugar intake persisted, with females exhibiting higher normalized sugar intake than males. Thus, normalization of sugar intake to body weight revealed sex differences under adlib-feeding conditions that were not detected in measures of operant responding. Additionally, the lack of a significant correlation between the initial lever pressing of rats and later lever pressing also argues against the possibility that the groups had a disproportionate high and low responders placed in them. These results suggest that baseline body weight and initial lever pressing does not inherently determine later operant response and therefore, supporting the interpretation that the sex differences observed are influenced by a combination of metabolic state and circadian cycle.

Although our current findings suggest that restricted feeding facilitates the emergence of sex-differentiated seeking and taking behaviors, with circadian phase influencing their expression, many past findings reveal sex differences in operant responding for sugar reward under adlib-feeding conditions both in the light phase [22] and in the dark phase [3-4, 7, 23-24]. These findings contrast with the lack of significant sex differences in our measures of total active-lever pressing, unrewarded active-lever pressing, and rewarded active-lever pressing under comparable feeding and circadian conditions. Others have also shown sex-differentiated palatable food consumption when rats are fed ad libitum, although sex differences have not been consistently observed [6]. Under light-cycle-adlib-feeding conditions, females exhibited greater palatable food consumption to males when intake was measures in absolute amounts [1, 5, 8, 16, 21-22] or when normalized to body weight [1, 5, 8, 16]. Similarly, females consumed more sugar in proportion to body weight than males under dark-phase-adlib-feeding conditions [3, 4]. While we found no significant main effect of sex in measures of rewarded active lever-responding under adlib-feeding conditions during either circadian phase, females consumed more sugar in proportion to their body weight in our normalized sugar intake measures under adlib-feeding conditions during both light and dark phases as reflected in previous literature. These discrepancies in operant responding may reflect sensitivities to methodological and procedural differences as previous studies used Long-Evans rats, progressive-ratio schedules and liquid sucrose reinforcers highlighting the parameter-dependent nature of earlier adlib work. Rather than testing under extreme schedule demands or using hyper-palatable solutions, the present study maintained a consistent FR1 schedule with solid sucrose reinforcement, which provides a baseline that is comparable to natural daily reward-seeking. Although adlib-feeding conditions were tested sequentially (dark cycle followed by the light cycle), the within-subject comparison allowed evaluation of operant responding during both circadian phases in the same animals following initial acquisition. Together, these results demonstrate that, under a low effort paradigm during a low-activity (light cycle) and satiated state (adlib-feeding condition), rats exhibit monomorphic reward-seeking behaviors. Additionally, sex differences in taking behaviors, when relative to body weight, can emerge in the absence of detectable sex differences of operant responding measures under the same conditions.

While considerable literature exists examining sugar seeking and sugar consumption under adlib-feeding conditions [1, 3-8, 16, 21-24], there is comparatively fewer studies using food-restricted conditions in either the light or dark cycle as a tool to examine sex differences in sugar seeking. Under dark-cycle-food-restricted conditions, operant responding for several types of palatable food was non-significant across sexes and reinforcement schedules [2]. These findings are inconsistent with our current results as sex differentiation emerged under the comparable feeding and circadian conditions, with males exhibiting greater operant responding for sugar reward even when the reward is unavailable. However, no significant rewarded active-lever responding or normalized sugar intake are observed under these conditions. Under light-cycle-food-restricted conditions, females initially acquire operant responding more rapidly than males in earlier phases of acquisition, but this sex difference is diminished over time [25]. Additionally, female rats demonstrate heightened sensitivity to palatable food cues under restricted access [22]. In contrast, the present study revealed the most pronounced sex differences in rewarded active-lever responding under food-restricted-light-cycle conditions, with males exhibiting greater rewarded lever pressing and greater normalized sugar intake than females. Although prior studies have examined sex differences in the light [8, 25] and dark phase [2], these studies employed Pavlovian conditioning procedures in which palatable delivery occurred independently of an instrumental response or used reinforcement schedules and reinforcers that differ from those used in this current study. By requiring food-restricted rats to actively respond for solid sugar across 10 days under an FR1 schedule in both the light and dark cycles, our paradigm allowed for evaluation of operant responding under consistent effort demands during distinct conditions. These results underscore the potential influence of metabolic state and circadian phase and their interactions on the expression of sex-differentiated reward seeking and taking.

In conclusion, our assessment of sex difference in operant responding for sugar reward and sugar consumption across various feeding states and circadian phases has revealed these two factors as potential influencers on sex-differentiated behaviors under baseline reinforcement demands. Food restriction is seen here as an important modulator of sex-differentiated sugar seeking, as greater sugar-seeking behaviors were observed during both periods of low-activity (light cycle) and high-activity (dark cycle) phases in comparison to the adlib-feeding cohort, with distinct patterns of sex-differentiated operant responding observed across circadian phases. Previous findings have observed sex-differentiated responding to cocaine under varied circadian phases [10] and when animals are food-restricted [11, 14], while others find no difference between sexes under light-cycle-food-restricted conditions [15]. A review of recent preclinical literature examining sex differences in opioid and psychostimulant craving and relapse behaviors has observed inconsistent findings across drug types and behavioral paradigms [26]. Although variability in species, strain, behavioral paradigm, and reward type may contribute to the inconsistencies in the literature, the present study highlights the importance of considering environmental and physiological conditions when examining sex-differentiated behaviors. Thus, examining the effects of feeding status and circadian phase on sex-differentiated opioid- and psychostimulant-seeking under an FR1 schedule may reveal whether the patterns seen in the present study extend to drug rewards. Additionally, further investigation is needed to assess sex-differentiated operant responding for sugar reward after a period of forced abstinence across similar conditions. This may provide insight into whether patterns of sex-differentiated sugar-seeking during initial acquisition reflects persistent relapse-like responding. Furthermore, evaluating initial 10 d sugar acquisition under light-cycle-adlib-feeding could be valuable in decoupling circadian phase influence on sex differentiated reward-seeking behaviors. Finally, replication of all experimental conditions will help further assess the potential biological influences of estrous on female operant responding under varying physiological states. These future studies may provide further insight into the contribution of physiological and environmental factors to the expression of sex differences in addiction-related behaviors.

## Declarations

### Ethics approval and consent to participate

All animal care and experimental procedures were performed in accordance with the National Institutes of Health (NIH) *Guide for the Care and Use of Laboratory Animals* and were approved by the Institutional Animal Care and Use Committee (IACUC) at Mercer University School of Medicine (Protocol #A251002001).

### Consent for publication

Not applicable.

### Availability of data and materials

Data sets generated and analyzed during the current study are available from the corresponding author upon reasonable request.

### Competing interests

No competing interests.

### Funding

This research was supported by internal research funds provided by the Mercer University School of Medicine.

### Authors’ contributions

JMZ, LNC, UPP, FLV, and AG contributed to the current study’s conceptualization and experimental design. JMZ, LNC, AJVC, UPP, FLV, ADP, FMH, SBP, CEA, CAB, JCG, RCR, AD, and DKP contributed to behavioral testing, biological specimen analysis, and general data collection. JMZ and AG performed statistical analyses, prepared figures, and drafted the manuscript. All authors read and approved the final manuscript.

## Acknowledgements

The authors thank the Mercer University animal care facility staff and vet Dr. Rachel Wier for assistance with animal care.

---

**Diagram 1.**
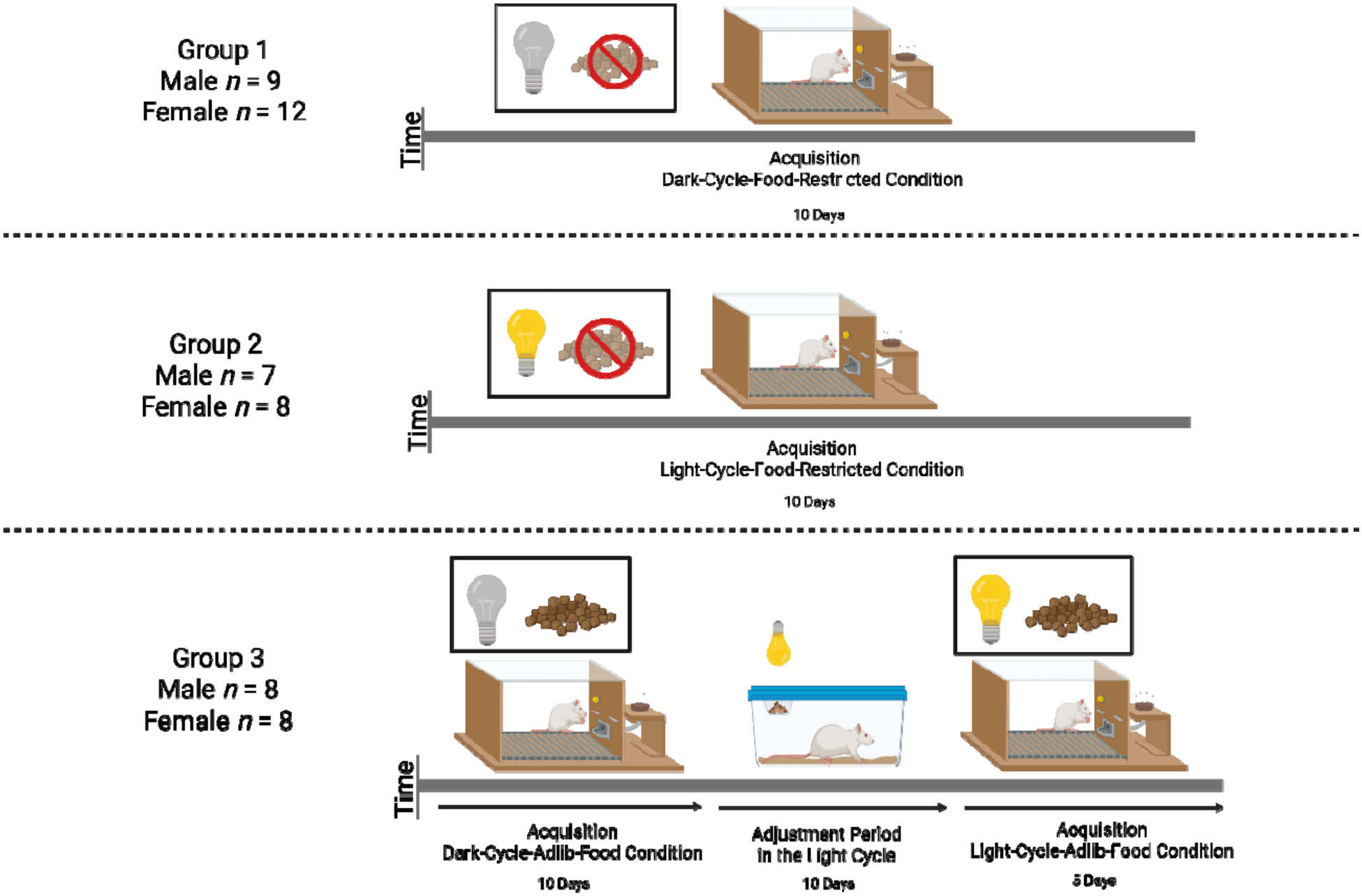
Experimental Conditions and Timelines for Sugar Acquisition. Created in BioRender. Gheidi, A. (2026) https://core.local.biorender.dev/api/short-link/hmw5cfe

## Notes

### Competing Interest Statement

The authors have declared no competing interest.

