## Supplemental Figures for "Sex Differences in Sugar Seeking Depend on Satiety and Circadian Phase"

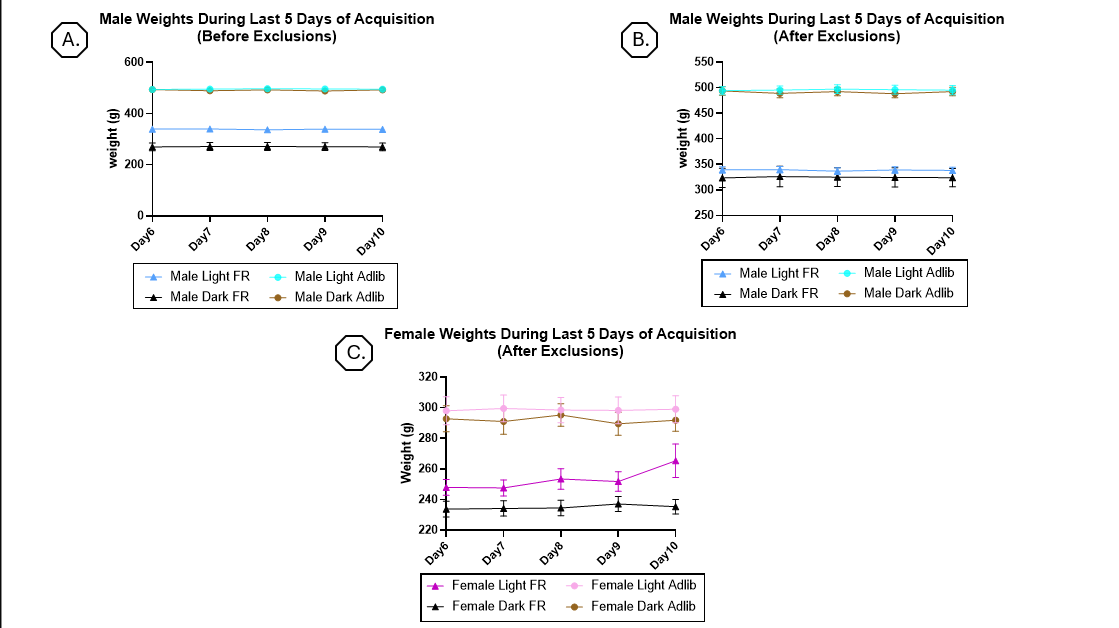

**Supplemental Figure 1. Weight-based Exclusions of Males and Temporal Exclusions of Females**

***1a.*** Significant main effects of Feeding Status (*F* (1, 39) = 125.5, *****p* < 0.0001) and Light Cycle (*F* (1, 39) = 4.656, **p* = 0.0372). ***1b.*** Only a significant main effect of Feeding Status (*F* (1, 28) = 169.2, *****p* < 0.0001) remains after weight-based exclusions. ***1c.*** Only a significant main effect of Feeding Status (*F* (1, 40) = 75.97, *****p* < 0.0001) is observed after exclusions of animals with incomplete acquisition periods.

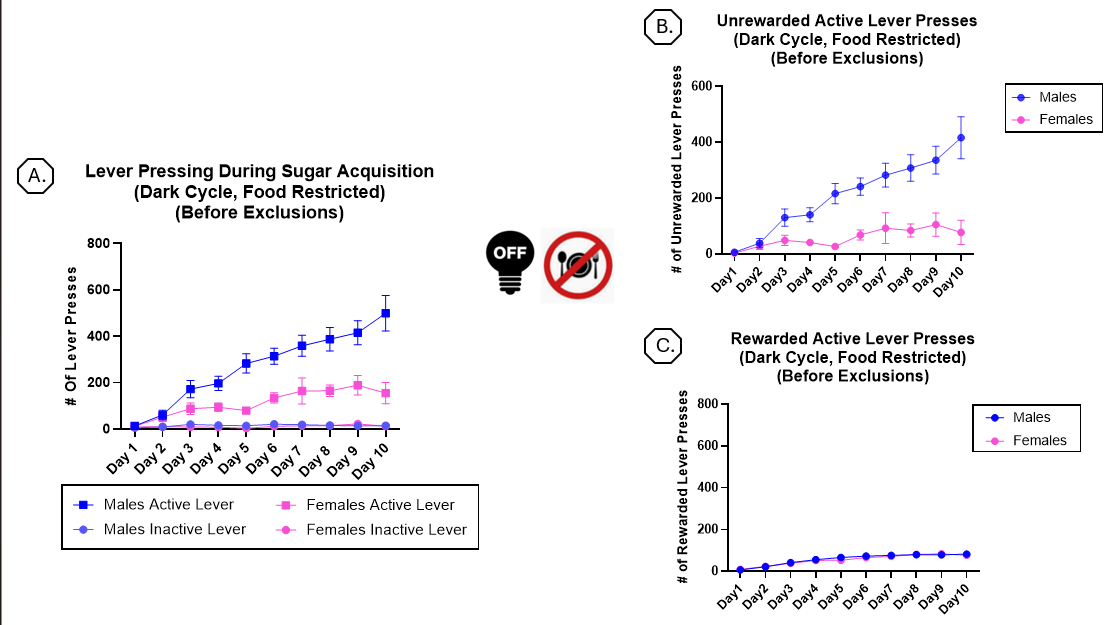

**Supplemental Figure 2. Weight-Based Exclusions Show Consistent Sex Differentiation With Prior Findings When Included**

***2a***. Significant main effects of Day (*F* (9,190) = 11.30, *****p* < 0.0001), Sex (*F* (1, 190) = 69.58, *****p* < 0.0001), and Lever Type (*F* (1, 190) = 342.5, *****p* < 0.0001). Significant interactions of Day x Sex (*F* (9, 190) = 3.140, ***p* = 0.0015), Day x Lever Type (*F* (9, 190) = 11.32, *****p* < 0.0001), Sex x Lever Type (*F* (1, 30) = 63.47, *****p* < 0.0001), and Day x Sex x Lever Type (*F* (9, 30) = 3.054, **p* = 0.0102). ***2b.*** Significant main effects of Day (*F* (9, 270) = 12.77, ****p* < 0.001) and Sex (*F* (1, 30) = 16.56, ****p* < 0.001). Significant interaction of Day x Sex (*F* (9, 270) = 5.449, ****p* < 0.001). ***2c.*** Only a significant main effect of Day (*F* (1.803, 54.1) = 70.50, ****p* < 0.001) was observed.

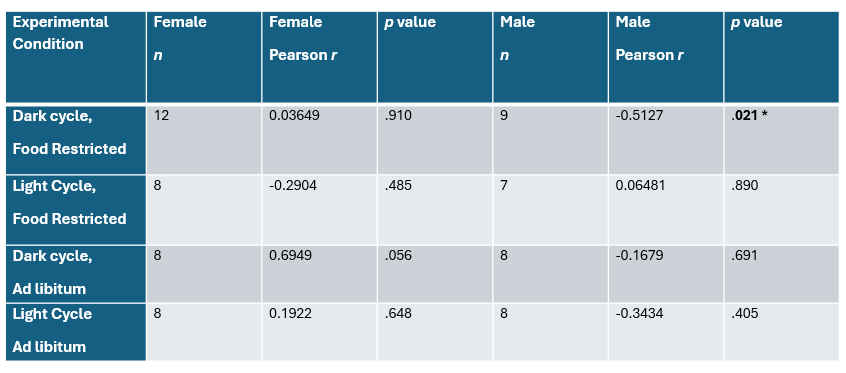

**Supplemental Table 1. Pearson Correlation Analyses Between Mean Body Weight Before Weight-Based Exclusions and Mean Active Lever Pressing During the Final Five Sessions Across Sexes Reveal Consistent Results With Prior Findings**
